# Nucleotide Arrangement Encodes Biophysical Signatures for CRISPR–Cas Classification

**DOI:** 10.64898/2026.12.02.770791

**Authors:** Sashikanta Barik, Parthasarathi Sahu, Koushik Ghosh, Hemachander Subramanian

## Abstract

The direct repeats of CRISPR–Cas systems participate in all three stages of the CRISPR–Cas defense mechanism, from adaptation to interference, suggesting that they encode functional properties beyond their role as sequence signatures. Here, we link the spatial arrangement of nucleotides in hypothetical 8-bp sequences to their strand-separation and hybridization dynamics by incorporating the *sequence-dependent asymmetric cooperativity* model to understand the functional significance of sequence architecture. Sequences with similar nucleotide content show distinct kinetic behavior; in particular, sequences with identical GC content differ in strand dynamics depending on how G and C bases are distributed. We characterize these arrangements using cumulative skew profiles: the RY-skew captures the distribution of purines and pyrimidines, and the GC-skew and AT-skew capture the distribution of G relative to C and of A relative to T, respectively. The skew profiles of the direct repeats resemble those of hypothetical RY sequences with shorter strand-separation and hybridization times. The skew profiles reveal distinct pairwise similarities among CRISPR–Cas types, with Type I resembling Type IV, Type II resembling Type V, and Type III resembling Type VI, which may reflect underlying functional and evolutionary relationships. Building on these biophysical insights, we show that skew profiles enable robust classification of CRISPR–Cas subtypes with a deep-learning framework, achieving an overall accuracy of 87.15%, a Matthews correlation coefficient (MCC) of 0.85, and a mean AUC of 0.98. The observed similarities in the skew profiles across this classification provide insight into the underlying evolutionary relationships among different subtypes. These results identify skew profiles of direct repeats as an underappreciated source of biophysical information and offer a mechanistically informed route to CRISPR–Cas classification that does not rely on Cas gene signatures alone.

## 1 Introduction

The CRISPR-Cas system is an adaptive immune mechanism in prokaryotes that defends against foreign mobile genetic elements by integrating novel sequences (spacers) from invaders to store invasion memory [1, 2, 3, 4, 5, 6]. This memory is later used to prevent subsequent invasions [7, 8, 9]. This interference process is carried out by an effector complex. Based on this effector complex, the CRISPR-Cas system is divided into two classes: Class 1 and Class 2. Class 1 CRISPR-Cas systems use a multi-subunit complex with multiple Cas proteins as the effector complex, while Class 2 systems use a single, multi-domain effector module for interference. Each class is further divided into 3 types: Class 1 comprises types I, III, and IV, and Class 2 comprises types II, V, and VI, depending on their distinct effector complexes with corresponding signature Cas proteins, and each type is further divided into several subtypes [10, 11, 12, 13].

Conventional CRISPR–Cas classification approaches rely primarily on Cas-protein sequence relationships, signature Cas genes, gene repertoires, and the organization of CRISPR–Cas loci [11, 14, 10, 15, 16]. These studies trace evolutionary connections and origins of CRISPR-Cas systems based on the presence or absence of similar genes. A few classification models focus primarily on the properties of the direct-repeat sequences of CRISPR-Cas systems rather than the complete architecture [17, 18, 19]. These models aim to classify CRISPR–Cas systems without relying on Cas-gene information, thereby enabling classification when Cas genes are absent or unavailable in metagenomic or fragmented genomic data. These repeat-based classification models focus on both engineered and biological features of the direct repeat, such as one-hot encoding of the direct repeat as an engineered feature to represent the complete sequence and GC content, k-mer sequence/frequency, direct repeat length, palindromic index, etc., as biological features. However, sequence-based approaches generally lack biophysical features of direct repeats, which may provide additional mechanistic insights into their structural and functional properties. Incorporating such biophysical features into the model could therefore provide complementary information and improve the discrimination and classification of different CRISPR-Cas subtypes.

The dynamics of the direct repeat are important for understanding the CRISPR-Cas system, as the direct repeat participates in all three stages of the defense mechanism: adaptation (acquisition of memory about the infection), expression (processing of CRISPR array to crRNAs), and interference (targeting and degradation of the invading nucleic acid). Previous studies have demonstrated the functional importance of the direct repeat in determining the spacer acquisition efficiency [20, 21, 22, 23]. In the other two stages, a portion of the direct repeat contributes to the secondary structure of the crRNA, and alterations in its sequence or secondary structure can affect crRNA processing and interference activity [24]. Because RNA secondary-structure formation is governed by kinetically competing processes of base-pair formation and dissociation [25, 26, 27], sequence-dependent hybridization and de-hybridization kinetics within the direct-repeat region may influence the formation and stability of crRNA secondary structures during maturation. Such alterations in the crRNA conformational ensemble could, in turn, affect its interaction with the effector complex and thereby modulate interference activity.

Here, we demonstrate evolutionary and functional relationships among the CRISPR-Cas systems by understanding the dynamics and sequence architecture of their direct repeats. The sequence dynamics, specifically strand separation (unzipping) and hybridization (zipping), depend on the sequence architecture, which we establish by implementing the *sequence-dependent asymmetric cooperativity* model. We then define different types of skew profiles to capture the nucleotide arrangement of the direct repeats. The RY skew profile is defined to capture the purine (R) and pyrimidine (Y) distribution, while the GC and AT skew profiles capture the distribution of strong nucleotides, guanine (G) and cytosine (C), and weak nucleotides, adenine (A) and thymine (T), respectively. We demonstrate evolutionary and functional connections among the CRISPR-Cas systems based on similarities in their skew profiles. We further develop deep-learning networks based on one-dimensional convolutional neural networks (1D CNN) to classify the CRISPR-Cas subtypes using the skew profiles as the input.

## 2 Methodology

### 2.1 Sequence-dependent asymmetric cooperativity model

Here we implement a kinetic model, the *sequence-dependent asymmetric cooperativity* (SDAC) model, to capture the role of sequence kinetics in the dynamics of direct repeats, such as strand separation and hybridization. SDAC premises that the formation and dissociation of a base pair is influenced by its 5′ and 3′ nearest-neighbor already-formed base pairs. This influence exerted by the already-formed base pair is kinetic and asymmetric, with the formation/dissociation of the adjacent base pair being affected unequally in the 5′ and 3′ directions, depending on the orientation of the base pair. For instance, an already-present base pair 5′-Y-3′/3′-R-5′ (R for purine and Y for pyrimidine) decreases the kinetic barrier height (catalyses) of its 3′ nearest-neighbor base pair and increases the barrier height (inhibits) of its 5′ nearest-neighbor base pair for formation/dissociation, as shown in Fig. 1a. Changing the orientation of the base pair by rotating the base pair by 180^*°*^ (5′-Y-3′/3′-R-5′ *→* 5′-R-3′/3′-Y-5′), reverses the direction of influence; i.e., the base pair 5′-R-3′*/*3′-Y-5′ decreases and increases the kinetic barrier heights of its 5′ and 3′ nearest-neighbor base pairs, respectively. A detailed description of the model, along with experimental support for these premises, is provided in Refs. [28, 29].

**Figure 1:**
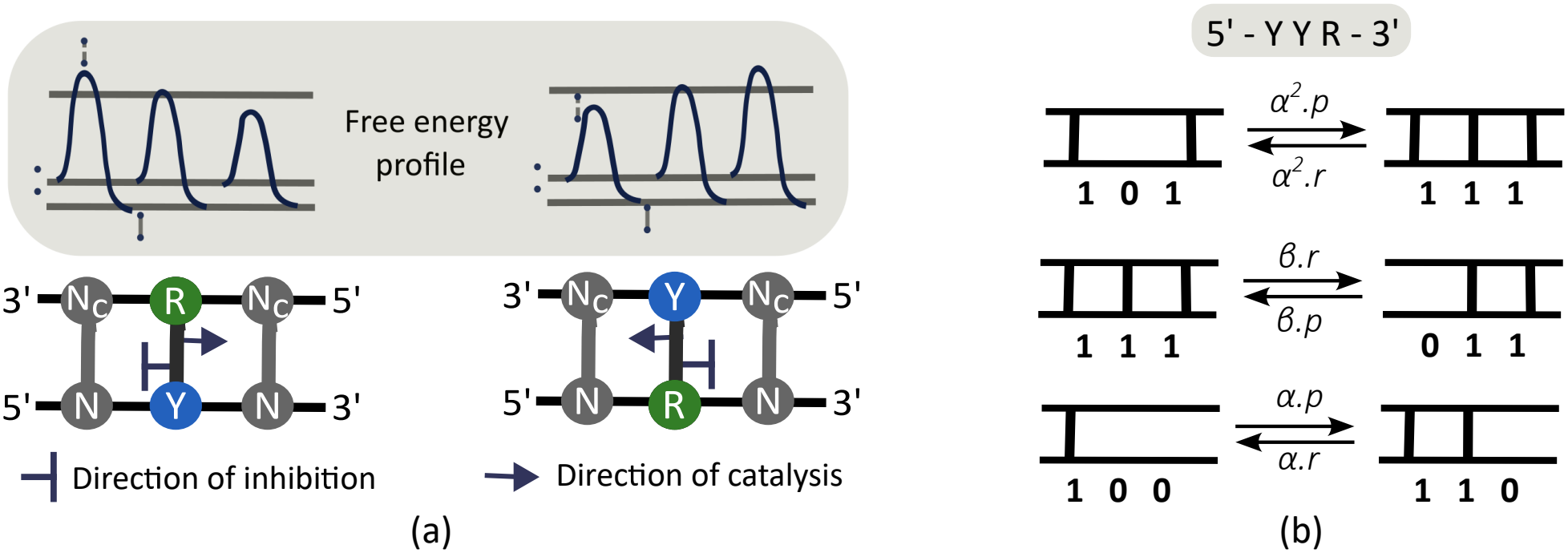
Demonstration and implementation of sequence-dependent asymmetric cooperativity (SDAC) model. **(a)** Schematic representation of the premises of SDAC. The base pair 3^′^-R-5^′^/5^′^-Y-3^′^ lowers and raises the kinetic barrier heights of its right and left nearest-neighbor base pairs, respectively, for formation/dissociation. Whereas 3^′^-Y-5^′^/5^′^-R-3^′^, which is a 180^°^ rotation of the base pair 3^′^-R-5^′^/5^′^-Y-3^′^, reverses this directional influence, lowering and raising the kinetic barriers of its left and right nearest-neighbor base pairs, respectively, for their formation/dissociation. **(b)** Implementation of SDAC in the base-pair dynamics (base-pair formation and dissociation) for the sequence 3^′^-RRY-5^′^/5^′^-YYR-3^′^. The sequence-dependent effects are incorporated through the kinetic parameters α and β, representing the catalyzing and inhibiting effects, respectively, which modulate the intrinsic formation (p) and dissociation (r) rates of a base pair in the presence of neighboring base pairs. In the absence of neighboring base pairs, SDAC does not alter the intrinsic formation and dissociation rates.

### 2.2 Mean first passage time (MFPT) analysis of strand dynamics

Incorporating the above sequence-dependent kinetics into a Continuous-time Markov chain (CTMC) framework allows us to characterize and segregate the sequences based on their rates of strand separation and hybridization. A Markov chain is constructed on a state space *S* consisting of *N* discrete states, {*s*_1_, *s*_2_, *s*_3_, …, *s*_*N*_}, where each state represents a possible configuration of a double-stranded DNA (dsDNA) segment according to the presence or absence of individual base pairs during strand separation or hybridization. For a dsDNA segment of *n* bp, each base pair can exist in either a formed or dissociated state, resulting in *N* = 2^*n*^ possible configurations. Thus, the state space (*S*) for a 3-bp dsDNA segment can be represented as *{*111, 110, 101, 011, 100, 010, 001, 000*}*, comprising eight states, where 1 and 0 denote the presence and absence of a base pair, respectively. In this ordering, *s*_1_ = 111 and *s*_*N*_ = 000 correspond to the fully hybridized and fully separated states, respectively.

Transitions among these states are governed by a transition rule that permits only a single base-pair change, either formation or dissociation, at a time. For example, 111 ↔ 110 is an allowed transition, whereas 111 ↮ 100 is not a direct transition because two base pairs change simultaneously. Accordingly, a transition rate matrix *Q* is constructed based on this rule, with elements *q*_*ij*_ denoting the transition rate from state *s*_*i*_ to state *s*_*j*_, where *s*_*i*_, *s*_*j*_ ∈ *S*. We consider the intrinsic rates of formation and dissociation of any RY-base pair in the absence of nearest-neighbor base pairs to be *p* and *r*, respectively. While, *r*_*AT*_ and *r*_*GC*_ represent the dissociation rates of the weak (A-T) and strong (G-C) base pairs, respectively. We then introduce the sequence-dependent kinetic influence of a base pair on its nearest-neighbor base pairs, following the *sequence-dependent asymmetric cooperativity* model, with the help of kinetic parameters *α* and *β. α* and *β* are multiplicative factors that modulate the intrinsic formation and dissociation rates of any base pair, depending on the orientations of its nearest-neighbor base pairs, as shown in Fig. 1. *α* and *β* represent the catalyzing and inhibiting effects of an already-formed base pair, respectively, with *α >* 1 and *β <* 1. For example, the transition rates for the formation and dissociation of an RY-base pair with the catalyzing effect of one of its neighboring base pairs will be *αp* and *αr*, respectively (Fig. 1b). After incorporating all transition rates, the diagonal elements of *Q* are defined as 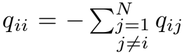, ensuring that each row of the transition rate matrix sums to zero.

Mean first passage time (MFPT), *τ*_*ij*_, is the average time taken by the Markov chain to reach a specified target state *s*_*j*_, starting from a state *s*_*i*_, where *s*_*i*_, *s*_*j*_ ∈ *S. τ*_*ij*_ is calculated by the matrix inversion of ℚ′ (Eq. 1), which is a modified rate matrix. ℚ′ is constructed by removing *j*^*th*^ (target state) row and column of *Q*.

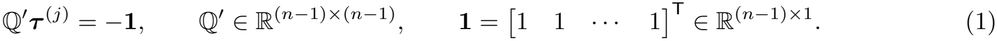

Here, ***τ*** ^(*j*)^ = [*τ*_1*j*_, *τ*_2*j*_, …, *τ*_(*N−*1)*j*_]^T^ denotes the vector of MFPTs to the target state *s*_*j*_, where each element represents the MFPT from the corresponding initial state to *s*_*j*_. Therefore, the MFPT for strand separation is calculated by considering *s*_1_, representing dsDNA with all base pairs present, as the initial state and *s*_*N*_, representing the absence of all base pairs, as the target state. Accordingly, the MFPT for strand separation is given by *τ*_1*N*_, i.e., first element of ***τ*** ^(*j*)^. The MFPT for hybridization is calculated by considering *s*_*N*_ as the initial state and *s*_1_ as the target state, with the corresponding MFPT given by *τ*_(*N−*1)1_, i.e., the last element of ***τ*** ^(*j*)^.

To minimize the thermodynamic preference for either the hybridized or dissociated state and demonstrate only the importance of sequence-dependent kinetics, we consider near the melting temperature base pairs for MFPT analysis. This allows us to investigate how nucleotide arrangement influences the relative ordering of strand separation and hybridization times. However, the MFPT analysis results hold for well below the melting temperature, illustrated in Fig. S4. The thermodynamic and kinetic parameters used in these calculations are provided in the *Parameter section* of the Supplementary Information.

### 2.3 Sequence analysis of direct repeats

The calculation of MFPTs for strand separation and hybridization in long DNA sequences (direct repeats exceeding 30 bp) is computationally expensive. Moreover, classification requires analyzing a large number of direct-repeat sequences, making MFPT calculations computationally impractical. Therefore, we establish the connection between the rate of strand dynamics and sequence architecture by using different skew profiles, cumulative RY, GC, and AT skews, as demonstrated in the *Results* section. These skew profiles of individual direct repeats are used as input features of our CNN model for classification. Furthermore, overall skew profiles of a group of sequences can be used to analyze the conserved sequence motifs among the classes, types, and subtypes of the CRISPR-Cas systems.

The cumulative RY skew profile is employed to capture the distribution and positional arrangement of purines (R) and pyrimidines (Y) in the direct repeats along 5′ *→* 3′. This profile provides a cumulative representation of nucleotide compositional RY asymmetry across the sequence and is calculated using Eq. 2.

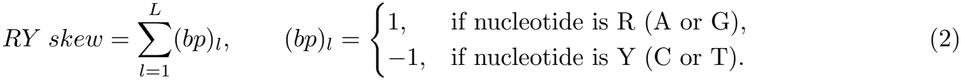

Where *l* denotes the position of a base pair along the 5′ *→* 3′ direction of a sequence of *L* bp long. Similarly, the GC and AT skew profiles provide the positional asymmetry between guanine (G) and cytosine (C), and adenine (A) and thymine (T), respectively. These skew profiles are calculated using Eq. 3 and 4.

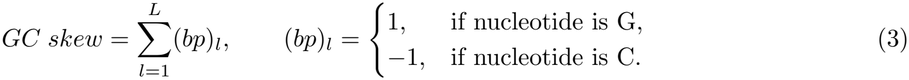

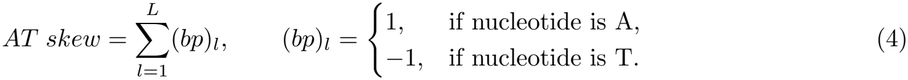

To analyze the overall sequence composition of a group of sequences, such as direct repeats of a class, type, or subtype, we align the sequences with respect to their corresponding central nucleotides. Each nucleotide is then converted into a numerical value of 1 or *−*1, according to the corresponding skew definition. The elements in each column of the resulting numerical array are summed to obtain a row vector, which is then normalized by the number of sequences contributing to each nucleotide position. We then calculate the cumulative sum of the normalized vector to obtain the overall skew profile. The algorithm used to generate the grouped RY-skew profile is illustrated in Fig. S1.

### 2.4 Framework for CNN

A one-dimensional convolutional neural network (1D-CNN) framework [30] is used for the multiclass classification of CRISPR-Cas direct repeats into different subtypes based on their cumulative RY and GC skew profiles (Fig. 2). Here, we consider 21 CRISPR-Cas subtypes that have more than 100 direct repeats to ensure sufficient samples for train–validation–test splitting (Fig. S2). Despite this filtering, the dataset remains highly imbalanced across subtypes, with the largest number of direct repeats present in subtype I-E (7,494) and the smallest in subtypes III-C (116) and V-K (135).

**Figure 2:**
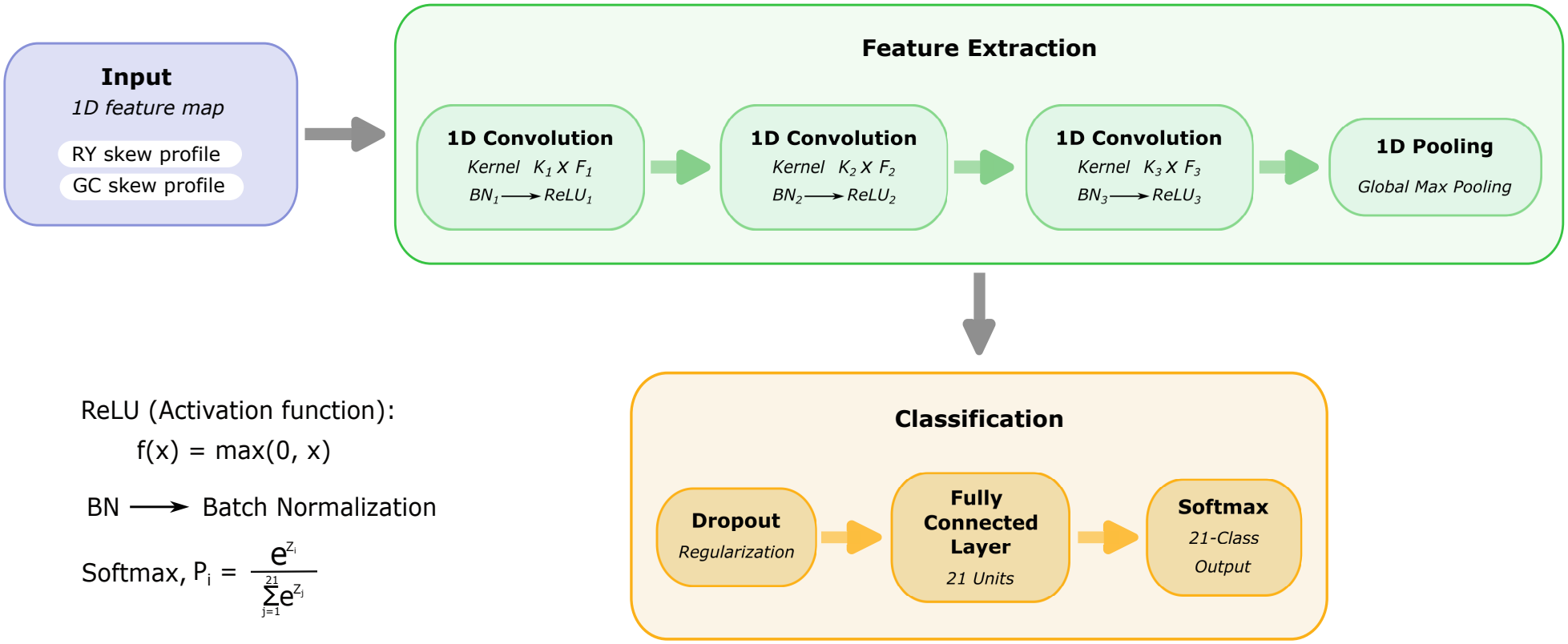
Schematic representation of the CNN architecture for CRISPR-Cas subtype classification. The blue box represents a 1D two-channel input with cumulative RY and GC-skew profiles as input features. The green box represents the feature extraction module, which consists of three convolutional blocks followed by a 1D global max-pooling layer. Each convolutional block has a 1D convolutional layer (K: kernel size; F: number of filters), followed by batch normalization (BN) and a rectified linear unit (ReLU) activation function. The extracted features are then passed through a dropout layer for regularization. A fully connected layer integrates all the features and provides 21 unnormalized scores (logits, z). These logits are then passed through a softmax function that converts these logits into prediction probabilities.

The input dataset (*X*) is constructed from the cumulative RY and GC skew profiles of the direct repeats, with each skew profile independently standardized using z-score normalization (Eq. 5). The dataset is subsequently divided into training, validation, and test sets. We select 10% of the dataset as the test set using stratified sampling to preserve the relative representation of each subtype. We then divide the remaining 90% into training (85% of the remaining dataset) and validation (15% of the remaining dataset) datasets.

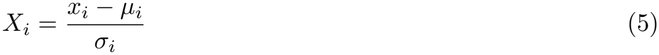

Here, *x*_*i*_ is the *i*-th skew-profile in the dataset *X*, and *X*_*i*_ represents the corresponding standardized skew-profile. *µ*_*i*_ and *σ*_*i*_ are the mean and standard deviation of *x*_*i*_, respectively.

The model uses a two-channel input (*X*) that passes through three consecutive convolutional blocks, as illustrated in Fig. 2. Each block consists of a one-dimensional convolutional layer, followed by batch normalization (BN) and a Rectified Linear Unit (ReLU) activation function [31]. The output after the first convolutional block can be defined as per Eq. 6.

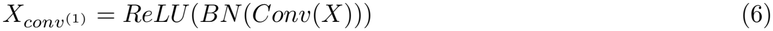

Where ReLU only selects the positive values and assigns zeros to negative values, following Eq. 7.

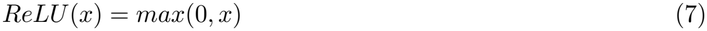

The first layer captures local nucleotide patterns in the input, and the subsequent layers progressively integrate these local features to capture higher-order and longer-range nucleotide-arrangement patterns associated with different CRISPR-Cas subtypes. After passing through the three convolutional blocks, the feature maps are downsampled using a pooling layer that reduces the size of the feature maps, reduces computation, and controls overfitting. Here, we use global max pooling, which selects the maximum activation from each filtered region. This layer captures the most useful features. A dropout layer is implemented just after the pooling layer to reduce overlapping/redundant patterns from the feature map, decreasing the chance of overfitting [32], before entering the fully connected layer. The fully connected layer integrates all learned features and produces the final unnormalized scores (logits) for each subtype. In our case, there will be 21 logits for each CRISPR-Cas subtype. These logits are passed through a softmax classifier that converts these logits (*z*) into probabilities (*P* (*y*), prediction probability for the *y*^*th*^ subtype) for classification [33], following Eq. 8.

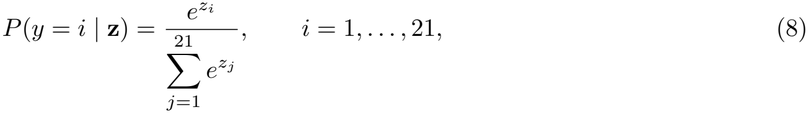

During the training process, we use the ADAM (Adaptive Moment Estimation) optimizer to minimize the loss function (*L*) [34]. A weighted cross-entropy loss function (Eq. 9) is implemented to address class imbalance and obtain optimized prediction probabilities [35].

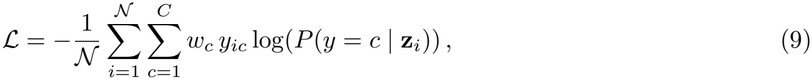

Here, *N* and *C* represent the total number of training samples (*N* = 24, 378) and the total number of subtypes (*C* = 21). *w*_*c*_ denotes the subtype-specific weight. These weights are calculated from the subtype distribution of the training dataset using Eq. 10. These weights assign greater importance to minority subtypes and lower importance to majority subtypes. This increases the contribution of underrepresented subtypes during training.

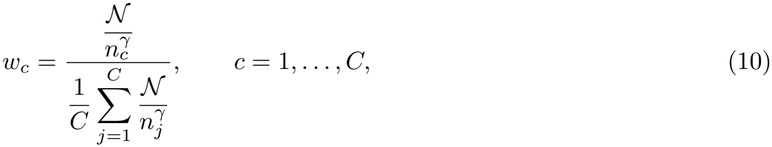

Where *γ* is a scaling parameter and *n*_*c*_ denotes the number of training samples of subtype *c. γ* can be regulated ([0, 1]) depending on the imbalance distribution of the dataset across subtypes. For *γ* = 0, all subtype-specific weights become equal, as in a balanced dataset. Small *γ* values (close to 0) significantly increase the weights of minority subtypes, forcing the model to focus on them. Therefore, the scaling parameter should be selected to provide higher importance to the minority subtypes without ignoring the majority ones. So that all the subtypes are treated evenly.

Here, we focus on improving the generalization capability of the CNN so that it can perform as well on new unseen data. Hence, we implement dropout, subtype-specific weights, L2 regularization, and validation patience to reduce the risk of overfitting. Dropout regularization removes a portion of activations randomly during training and helps the CNN model to learn more robust and distinct patterns. Subtype-specific weights promote balanced training by preventing the network optimization from being dominated by majority subtypes.

L2 regularization improves model generalization by controlling model complexity through penalizing large network weights. This encourages the network to learn smaller, more distributed weights. This is achieved by adding a penalty term to the classification loss function, where the penalty (*L*_*L*2_) is calculated as the product of the regularization coefficient (*λ*) and the sum of the squared network weights (*ω*) (Eq. 11). In addition, validation patience is incorporated to prevent overfitting to the training data. It serves as a stopping criterion during training: if there is no improvement in validation performance over a specified number of consecutive validation checks, the training process is terminated.

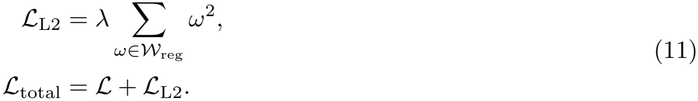

### 2.5 Classification Performance Metrics

The standard classification metrics, like accuracy, precision, recall, F1-score, AUC and Matthews correlation coefficient (MCC), are evaluated to quantify the classification performance [36, 37, 38]. These metrics are used to assess both the overall predictive performance of the models and their ability to correctly classify individuals.

Accuracy quantifies the fraction of correct predictions out of the total predictions by the model (Eq. 12). However, accuracy alone can mislead evaluation in the case of an imbalanced dataset like ours. For this reason, we need the following metrics at the subtype level.

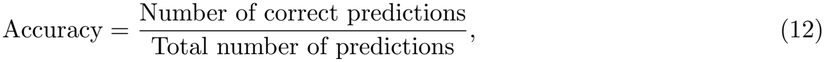

Precision of a subtype measures the fraction of positive predictions that are correctly predicted out of the total positive predictions by the model (Eq. 13). Similarly, recall of a subtype provides the sensitivity by measuring the fraction of correctly predicted positives out of the total number of actual true subtype (Eq. 14).

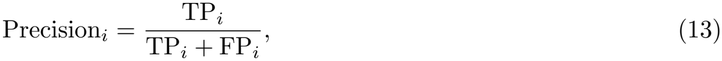

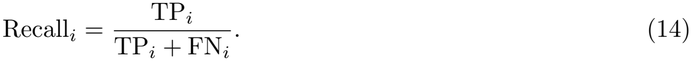

Where *i* represents a CRISPR subtype, *i* = 1, …, 21. TP, FP, TN, and FN represent true positives, false positives, true negatives, and false negatives, respectively.

Sometimes, there can be a mismatch between precision and recall, leading to misjudgment of the model. For instance, a model can have low recall and high precision values for a subtype if it correctly identifies only a small fraction of the actual samples belonging to that subtype. To counter this discrepancy between recall and precision, we require the F1 score, which is the harmonic mean of both recall and precision (Eq. 15).

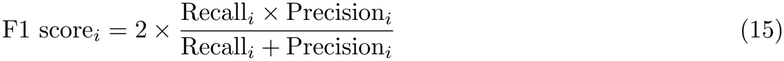

AUC-ROC is the area under the receiver operating characteristic (ROC) curve, which measures the model’s ability to distinguish between subtypes [38]. ROC shows the relation between the true positive rate (TPR), the proportion of actual positives that are correctly identified, and the false positive rate (FPR), the proportion of actual negatives that are incorrectly identified as positives (Eq. 16), at different classification thresholds, where the threshold determines whether a sample is assigned to a particular subtype (positive). An AUC (AUC-ROC) value close to 1 indicates that the model has a strong ability to distinguish between subtypes, whereas an AUC value close to 0.5 indicates that the model performs no better than random guessing without effectively capturing any discriminative patterns.

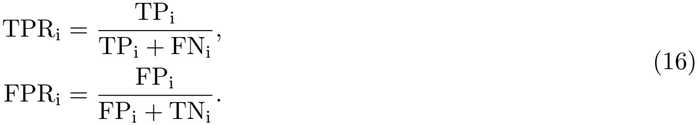

One of the important classification metrics is the Matthews Correlation Coefficient (MCC), which is particularly required for an imbalanced dataset to evaluate the strength of the predictions by the model. MCC provides a statistical measurement between predicted subtypes and true subtypes, considering all the positive and negative outcomes. MCC value approaches 1 for perfect predictions by the model.

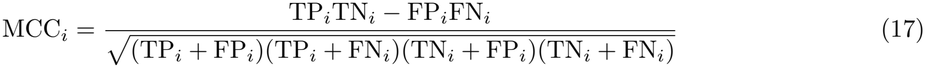

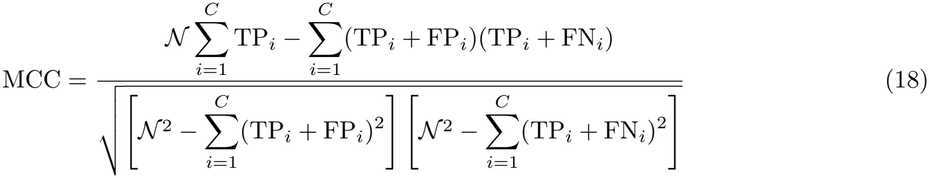

Eq. 17 and 18 calculate MCC for each subtype and overall MCC for the model, respectively. Eq. 13, 14, 15 and 16 give performance metrics (precision, recall, F1 score, and AUC, respectively) of each subtype. We have used average values of each subtype-specific metric, macro-precision, macro-recall, macro-F1 score, and macro-AUC, which assign equal importance to all subtypes irrespective of their sample sizes, for proper evaluation of the model.

## 3 Results

The direct repeats play a crucial role throughout all stages of the CRISPR–Cas defense mechanism, from adaptation to interference. These processes involve the strand separation (unzipping) and hybridization (zipping) of the direct-repeat sequence. Here, our results establish a relationship between DNA strand dynamics and nucleotide-arrangement patterns in a double-stranded DNA (dsDNA) segment. This suggests that similar nucleotide arrangements may have similar strand dynamics. Based on this biophysical insight, we explore the evolutionary and functional relationships among the subtypes by analyzing their nucleotide-arrangement patterns.

### 3.1 Role of nucleotide arrangement in strand dynamics

Here, we establish the relationship between nucleotide arrangement and strand dynamics, specifically strand separation (unzipping) and hybridization (zipping) through the MFPT analysis using the *sequence-dependent asymmetric cooperativity* model. We have analyzed 6 hypothetical 8-bp sequences composed of purines (R) and pyrimidines (Y) with different cumulative RY skew profiles (see Fig. 3). The first panel of Fig. 3 shows the cumulative RY skew profiles of the 6 sequences, and the lower two panels show their zipping (*τ*_*z*_) and unzipping MFPTs (*τ*_*uz*_). We calculated the MFPTs without considering any thermodynamic difference between strong (G-C) and weak (A-T) base pairs, i.e., the intrinsic dissociation rates (*r*) for all the base pairs are the same. Therefore, Fig. 3 shows the kinetic distinctions among the sequences.

**Figure 3:**
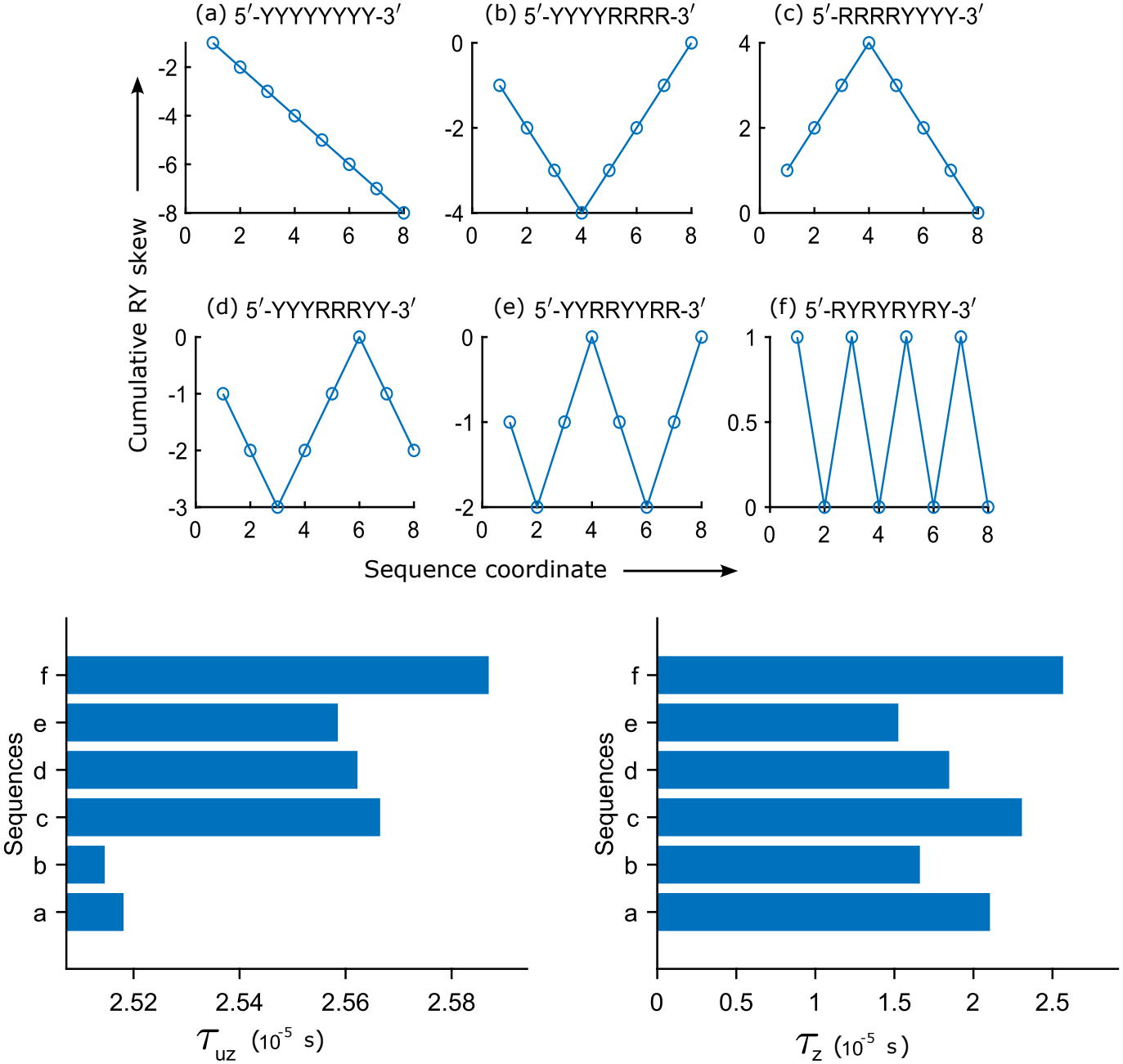
The figure illustrates cumulative RY-skew profiles of 6 different 8-bp sequences in the upper panel and their corresponding mean first passage time (MFPTs) for strand separation (unzipping, τ_uz_) in the bottom left and hybridization (zipping, τ_z_) in the bottom right panel. Sequences with a whole cumulative RY-skew profile that has single or multiple V shapes show lower MFPTs for both processes. Overall, the figure shows that the nucleotide arrangement of a sequence plays an important role in determining the MFPTs for strand separation and hybridization.

This analysis (Fig. 3) shows that sequences with distinct cumulative RY skew profiles exhibit different mean first-passage times (MFPTs) for both zipping (*τ*_*z*_) and unzipping (*τ*_*uz*_). Sequences with a single (sequence ‘b’) or multiple (sequences ‘d’ and ‘e’) V-shaped skew profiles generally exhibit lower MFPTs for both processes than the other sequences. Sequence ‘b’ has the lowest unzipping time and the second-lowest zipping (hybridization) time. In contrast, the homogeneous sequence (sequence ‘a’) has a lower unzipping time but a higher zipping time than sequences ‘b’, ‘d’, and ‘e’. Sequence ‘f’, with an alternate nucleotide arrangement of purines and pyrimidines, exhibits the highest MFPTs for both processes. Furthermore, sequences ‘b’ and ‘c’ have the same RY composition, with four purines and four pyrimidines, but they have different MFPTs. They have opposite characteristics: sequence ‘b’ has a V-shaped skew profile and lower MFPTs, while sequence ‘c’ has an inverted-V-shaped skew profile and higher MFPTs than most sequences. This suggests that the spatial arrangement of nucleotides determines the MFPTs/strand dynamics rather than the nucleotide composition.

The above results suggest that, if selection pressure demands faster strand separation and the ability to form secondary structures, evolution may select sequences with nucleotide arrangements similar to sequence ‘b’. Sequences having skew profiles similar to those of sequences ‘c’, ‘d’, and ‘e’ may also form secondary structures, but have comparatively higher MFPTs. Moreover, sequences with skew profiles similar to that of sequence ‘e’ can hybridize easily and may form stable structures as they have lower zipping times (*τ*_*z*_) and higher unzipping times (*τ*_*uz*_).

However, there can be multiple possible sequences under the same spatial arrangement of purines and pyrimidines. Considering this situation, we analyzed six different 8 bp sequences, each containing all four nucleotides (A, T, C and G) and 50% GC content, with the purine-pyrimidine distribution 5′-YYYYRRRR-3′ (sequence ‘b’ in Fig. 3). The MFPT of these sequences are calculated by considering the thermodynamic differences between strong (G-C) and weak (A-T) base pairs, i.e., the intrinsic rate of dissociation for strong (*r*_*GC*_) and weak (*r*_*AT*_) are different (*r*_*AT*_ *> r*_*GC*_) and the MFPT analysis is shown in Fig. 4. We observe that sequences with strong base pairs (G-C) located at or near the middle of the sequence, near the vertex of the skew profiles, such as sequences ‘b’, ‘c’ and ‘f’, have low *τ*_*uz*_ and high *τ*_*z*_. While sequences ‘a’, ‘d’ and ‘e’, which have weak base pairs (A-T) towards the middle of the sequence, exhibit high *τ*_*uz*_ and low *τ*_*z*_.

**Figure 4:**
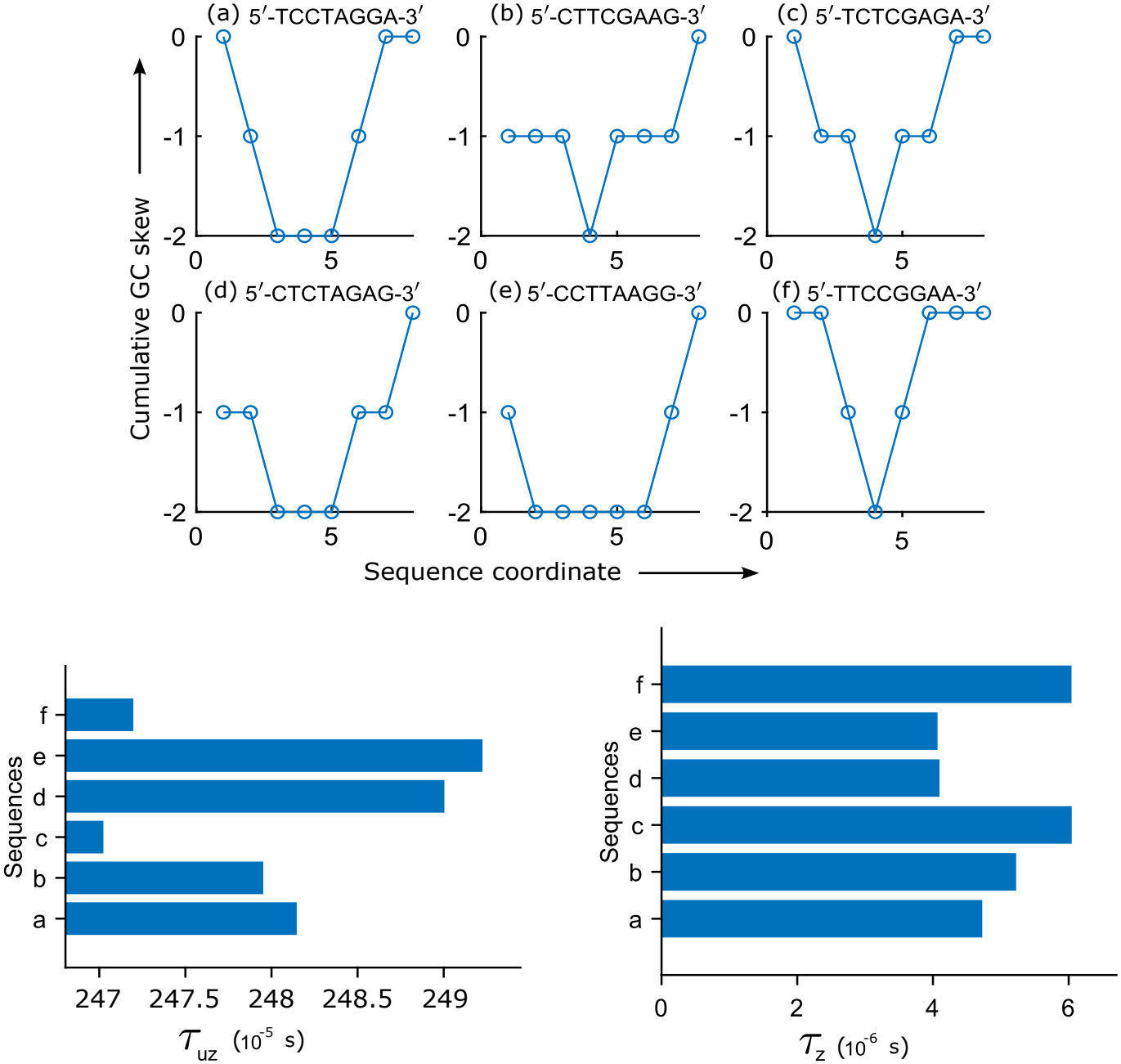
The figure illustrates the nucleotide arrangements of the six different 8 bp-long sequences, having four pyrimidines in the 5^′^-half and four purines in the 3^′^-half with 50% GC content in each sequence, through cumulative GC skew profiles (upper panel). Their corresponding MFPTs for strand separation (τ_uz_) and hybridization (τ_z_) are shown in the bottom-left and bottom-right, respectively. Sequences with strong base pairs (G-C) near the central region, such as sequences ‘b’, ‘c’, and ‘f’, have shorter strand separation times and longer hybridization times. On the other hand, sequences with weak base pairs (A-T) near the central region, such as sequences ‘a’, ‘d’, and ‘e’, show longer strand separation times and shorter hybridization times.

The above analysis suggests that if evolution favors sequences with a particular RY nucleotide arrangement, such as 5′-YYYYRRRR-3′, multiple sequences may still arise under different selection pressures. Although these sequences share the same RY distribution, differences in the spatial arrangement of strong/weak base pairs can lead to distinct strand dynamics.

Therefore, we can conclude that the RY and GC (or AT) distributions of a sequence together contain the biophysical insights of the strand dynamics. The RY skew profile can capture the differences in the strand dynamics of the sequences, enabling sequences to be clustered as per their sequence-dependent kinetics. The GC skew profile can distinguish sequences within clusters of similar RY skew profiles by capturing their thermodynamic influences on the strand dynamics.

### 3.2 Nucleotide arrangement of the direct repeats

Here, we analyze 32, 341 direct repeats from the dataset compiled in Ref. [19], which integrates two datasets from Refs. [17] and [18]. We characterize nucleotide-arrangement patterns by calculating the average cumulative RY and GC skew profiles (Eqs. 2 and 3) for each CRISPR-Cas type and subtype, as shown in Figs. 5 and S3, respectively. We obtain these overall skew profiles by aligning the sequences at their central base-pair positions (see Fig. S1 for the detailed algorithm). However, the relatively small number of long sequences (*>* 37 bp) introduces irregular oscillations at both ends of the aggregate skew profiles. To minimize the noise at the edges of the aggregate skew profiles, we restrict the analysis to sequences of length *≤* 37 bp.

**Figure 5:**
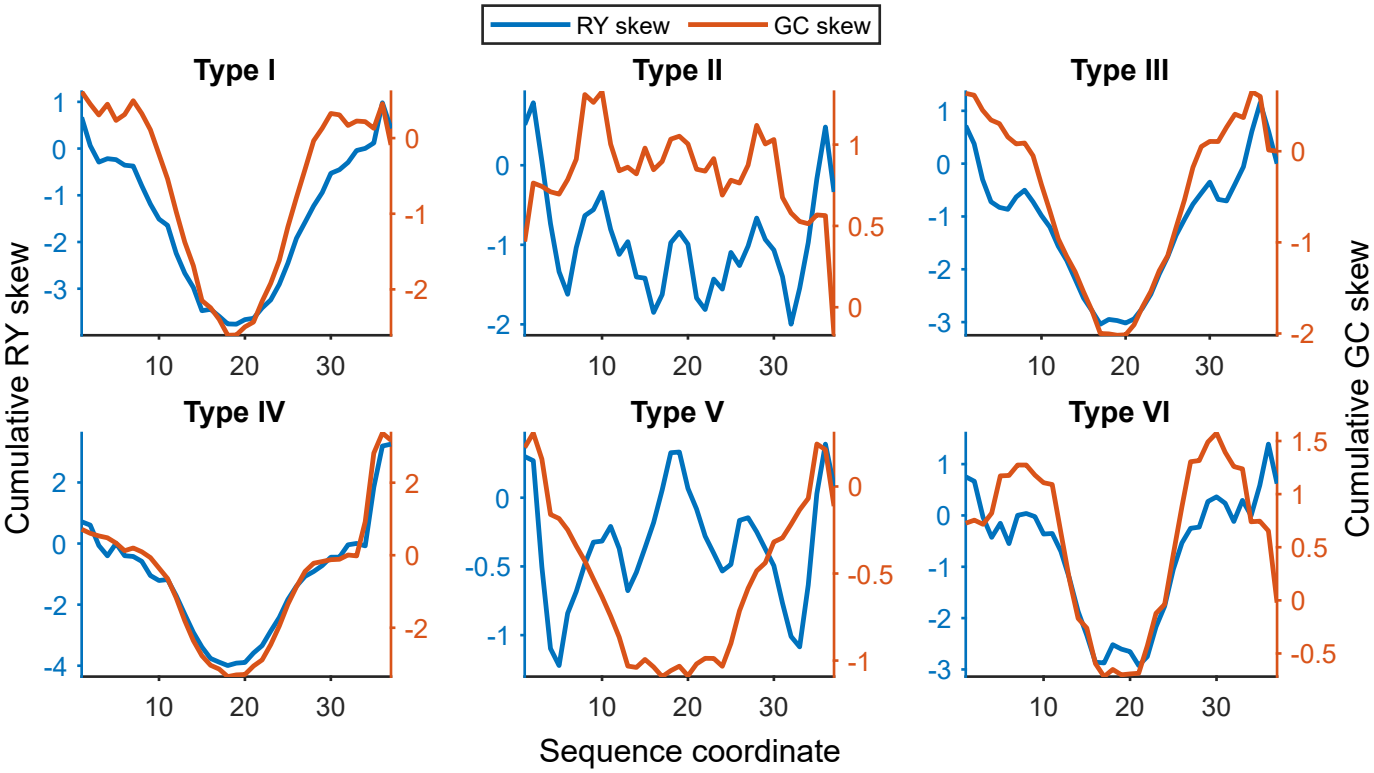
The figure illustrates the cumulative RY- and GC-skew profiles of different CRISPR-Cas types, shown in blue and orange curves, respectively. The x-axis of each panel represents the nucleotide position (sequence coordinate), while the left and right y-axes represent cumulative RY-and GC-skew profiles, respectively. The direct repeats of Types I, III, IV, and VI show V-shaped cumulative RY-skew profiles, while those of Type II and V show multiple V-shaped patterns with alternate stretches of purines and pyrimidines. The cumulative GC-skew profiles are similar across all CRISPR-Cas types except Type II.

In Fig. 5, Types I, III, IV, and VI show a ‘V’-shaped pattern in both cumulative RY and GC skew profiles, which is similar to the RY skew profile of the hypothetical sequence ‘b’ 5′-YYYYRRRR-3′ shown in Fig. 3. The RY skew profiles of these types show a pyrimidine enrichment in the 5′ half and a purine enrichment in the 3′ half of the sequence. Similarly, the GC skew profiles of these types show that the 5′ half of the sequence is enriched with cytosines (C) and the 3′ half is enriched with guanines (G). On the other hand, the RY skew profiles of type II and type V show an alternate pattern of purine and pyrimidine stretches, which are similar to the RY skew profile of the hypothetical sequence ‘e’ in Fig. 3. These results indicate that direct repeats may have shorter strand separation time (*τ*_*uz*_) and hybridization time (*τ*_*z*_) (see Figs. 5 and 3).

Comparing skew profiles across CRISPR-Cas classes, we observe that Class 1 systems (Types I, III, and IV) show similar patterns in both RY- and GC-skew profiles, whereas Class 2 systems (Types II, V, and VI) show more distinct patterns. Further segregation based on the depth and local oscillations of the skew profiles reveals that Types I and IV, as well as Types III and VI, show similar patterns in their RY-skew profiles. The RY-skew profiles of Types II and V do not closely resemble each other quantitatively, particularly in terms of skew magnitude and depth. However, they exhibit qualitative similarities in the overall pattern and periodicity of local oscillations in the cumulative RY-skew profile.

Such similarities in the skew profiles may provide insights into the diverse functional and evolutionary relationships observed between CRISPR-Cas systems. Previous studies have reported that Type IV systems can use the adaptation machinery of co-existing Type I systems. This indicates a division of labor in which Type I systems contribute to spacer acquisition, while Type IV systems may perform interference or other complementary functions [39]. Type IV systems also share compositional similarities with some minimalist Type I systems that have been recruited by Tn7-like transposons for RNA-guided transposition [40]. Although the evolutionary origin of Type IV remains unresolved, comparative studies suggest a closer evolutionary relationship between Type IV and Type III systems [41].

Although Type III and VI belong to different classes, their direct repeats have similar oscillations in their cumulative RY-skew profiles, which may indicate the existence of functional relationships between them. These two are the only known CRISPR–Cas types that target ssRNA of mobile genetic elements during interference, although they employ distinct molecular mechanisms. In Type III systems, HEPN (Higher Eukaryotes and Prokaryotes Nucleotide-binding) domains mediate RNA cleavage through the cOA–Cas10 (cOA: cyclic oligoadenylate) signaling pathway [42, 43, 44]. In contrast, Type VI systems employ Cas13, which contains two distinct HEPN domains that mediate both target-specific RNA cleavage and collateral RNase activity [45, 46, 12].

The similarity in RY-skew profile oscillations between Type II and V may represent their shared molecular features. For instance, Type II and some Type V CRISPR–Cas systems use tracrRNA (trans-activating CRISPR RNA), which contains sequences complementary to the repeat regions of the pre-crRNA and facilitates crRNA maturation and interference [47, 48, 49]. Furthermore, Type II and V CRISPR–Cas effectors are thought to have evolved from TnpB proteins, a family of transposon-associated RNA-guided enzymes, suggesting a shared evolutionary origin and functional relationship between these systems [50, 12].

### 3.3 Classification of CRISPR-Cas subtypes based on the GC and RY skew profile

The above analysis shows that cumulative skew profiles of direct repeats can provide the functional and evolutionary features of a CRISPR-Cas system. Therefore, we choose the cumulative RY- and GC-skew profiles to incorporate the biophysical insights into the repeat-based classification of CRISPR-Cas subtypes. The RY skew profile captures the overall purine-pyrimidine arrangement, and the GC skew profile captures local variations in the nucleotide arrangement of a direct repeat. The performance metrics of this RY-GC-CNN model are presented in Fig. 6.

**Figure 6:**
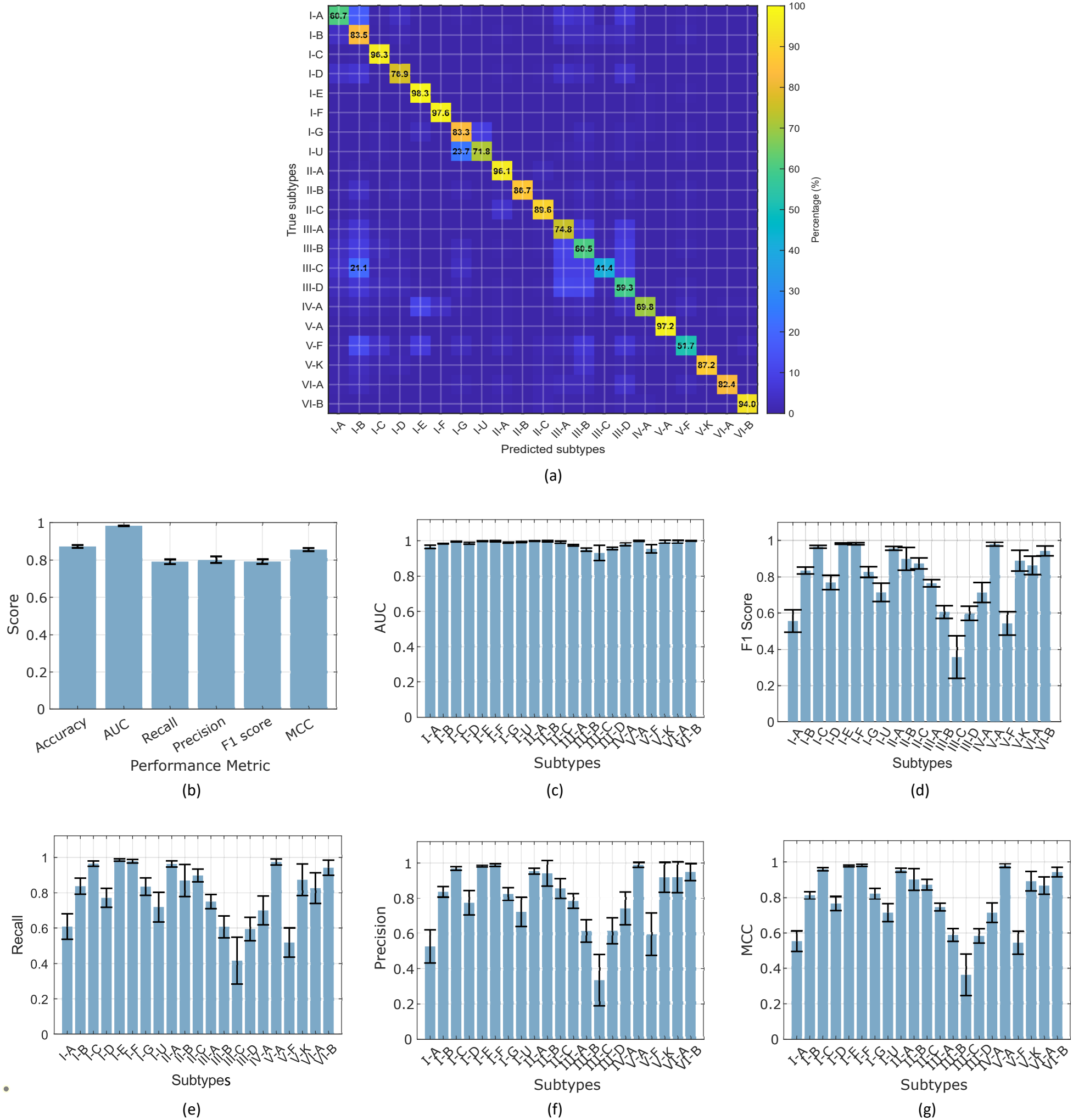
The figure illustrates the classification performance of the RY-GC-CNN model, which uses a two-channel input comprising the cumulative RY- and GC-skew profiles of direct repeats for CRISPR-Cas subtype classification. All performance metrics are averaged over 50 independent runs, with variability indicated by black vertical error bars in the bar plots. **(a)** Confusion matrix showing classification performance as percentages. The predicted subtypes are along the x-axis, and the true subtypes are along the y-axis. The diagonal elements show the prediction percentage of true subtypes. **(b)** Overall classification performance of the model in terms of accuracy, area under the receiver operating characteristic curve (AUC), recall, precision, F1 score, and Matthews correlation coefficient (MCC). **(c–g)** Subtype-specific performance in terms of (c) AUC, (d) F1 score, (e) recall, (f) precision, and (g) MCC.

The performance of the RY-GC-CNN model is presented as a confusion matrix and as bar plots of individual metrics, such as accuracy, AUC, recall, precision, F1 score, and MCC, in Fig. 6. All the metrics are aggregated over 50 independent runs. Each cell of the confusion matrix in Fig. 6a represents the mean prediction percentage across these runs. The x-axis represents the predicted subtypes, whereas the y-axis represents the true subtypes. Thus, the diagonal entries indicate the percentage of correctly classified sequences for each subtype, i.e., the prediction percentage of each subtype. The light and dark yellow diagonal cells represent subtypes with high prediction accuracy (*≥*80%). These subtypes are I-B, I-C, I-D, I-E, I-F, I-G, II-A, II-B, II-C, III-A, V-A, V-K, VI-A, and VI-B. Similarly, the light and dark green diagonal cells show subtypes with moderate accuracy (*≥*50%). The subtypes in green are I-A, I-U, III-B, III-D, IV-A, and V-F. Among all subtypes, III-C, in the light blue diagonal cell, has the lowest classification accuracy of 41.4%, which may be attributable to the limited number of direct repeats available for training, validation, and testing (Fig. S2), suggesting substantial class under-representation.

The light blue patches in Fig. 6a indicate confusion in predicting true subtypes. A light blue patch is present near the diagonal elements of subtypes III-B, III-C, and III-D in the confusion matrix. Though the patch contains very small classification probabilities less than 20%, this provides insights into the sequence-specific homology in the direct repeats among the subtypes of Type III. Compared with other types of subtypes, Type III subtypes have conserved nucleotide architecture in the direct repeats, which is also observed in Ref. [19]. Furthermore, the heatmap shows some confusion between Type I and III, which may be associated with the presence of high architectural similarity in the protein subunits during the formation of the effector complex and potentially shared evolutionary ancestry [51, 52, 16]. Subtypes III-B or III-C and Type I share similar direct repeat sequences in strains where Type I possesses cas1/2 genes, whereas Type III-B or III-C lacks them [53, 54, 55]. This similarity helps Cas1/2 of Type I to recognize the direct repeats of Subtype III-B or III-C for spacer integration. A strong similarity is also observed when classifying subtypes I-G and I-U. This shows that some of the subtype I-U direct repeats have a similar nucleotide arrangement to that of subtype I-G.

We also evaluated the performance metrics at both the model and subtype levels. The bar heights represent the mean values, while the error bars indicate the variation across 50 independent runs, as shown in Fig. 6b–g. We achieved an overall classification accuracy of 87.15% with 0.85 as the Matthews Correlation Coefficient (MCC), shown in Fig. 6b. We have also observed significant values in AUC, recall, precision, and F1 score. At the subtype level, AUC, F1-score, recall, precision, and MCC are illustrated in Fig. 6c-g, respectively.

All subtypes show high individual AUCs (see Fig. 6c), indicating strong classification among the CRISPR-Cas subtypes. The subtype-specific F1 scores in Fig. 6d, recalls in Fig. 6e, precisions in Fig. 6f, and MCCs in Fig. 6g show that the model performs moderately on the subtypes I-A, III-B, III-C, III-D, and V-F, indicating the existence of class imbalance even with the application of subtype-specific weights. Most of the subtypes have MCC equal to or greater than 0.8, which shows the presence of strong correlation between the predicted subtypes and true subtypes.

### 3.4 Comparative Analysis of Model Performance Using Individual Features as Single-Channel Inputs

Here, we compare the classification performance of CNN models trained on individual cumulative skew profiles—RY, GC, and AT—to assess the discriminatory information contributed by each profile. The CNN architecture was kept identical to that described above, except that the input consisted of a single channel rather than two. Figs. 7a–c show the confusion matrices for the RY-CNN, GC-CNN, and AT-CNN models, respectively, using the corresponding cumulative skew profiles as input features. These figures show that each CNN model predicts some subtypes with relatively high classification accuracy, whereas other subtypes are frequently confused with one another. Although each skew profile captures distinct aspects of the sequence characteristics relevant to subtype discrimination but do not fully resolve all subtype-specific differences. Therefore, the combined RY–GC skew profile input can capture other relevant classification patterns and reduce misclassification.

**Figure 7:**
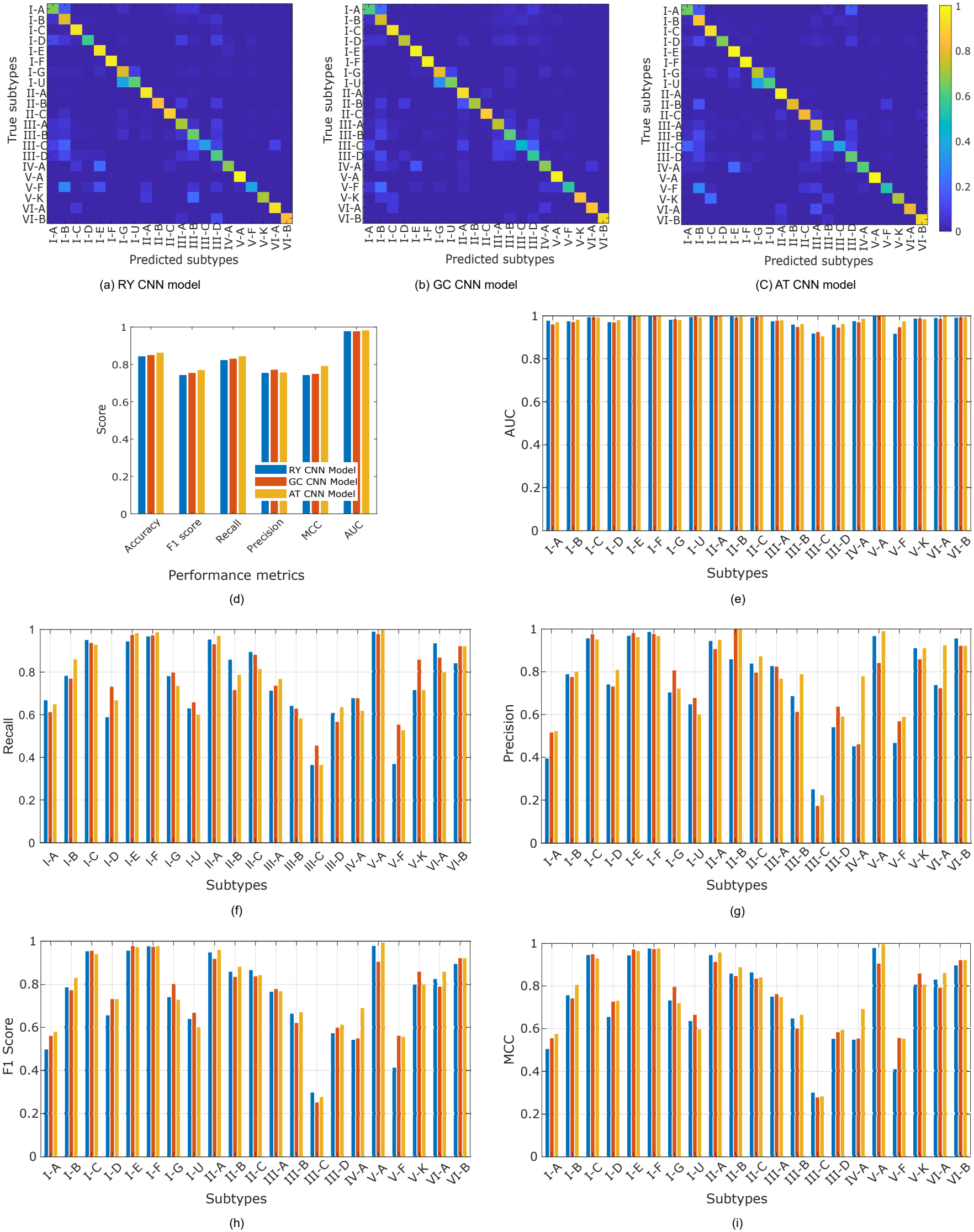
The figure illustrates the comparison of the classification performance of the RY-CNN (blue), GC-CNN (orange), and AT-CNN (yellow) for CRISPR-Cas subtype classification using single-channel inputs as cumulative RY, GC, and AT skew profiles, respectively. **(a-c)** Confusion matrices for the RY-CNN, GC-CNN, and AT-CNN models, respectively. Predicted subtypes are on the x-axis, true subtypes are on the y-axis, and the cell values indicate prediction percentages. **(d)** Comparison of model-specific performance metrics including accuracy, area under the receiver operating characteristic curve (AUC), recall, precision, F1 score, and Matthews correlation coefficient (MCC). **(e-i)** Comparison of subtype-specific performance in terms of (e) AUC, (f) recall, (g) precision, (h) F1 score, and (i) MCC.

Fig. 7d compares the overall classification performance of the three models, while Figs. 7e-i compare the subtype-specific AUC, recall, precision, F1 score, and MCC, respectively. The RY-CNN, GC-CNN, and AT-CNN models are represented by blue, orange, and yellow bars, respectively. These results indicate that the classification performance by each skew profile differs across subtypes. For subtype III-A, GC-CNN achieves the highest MCC among the three models, whereas AT-CNN and RY-CNN achieve the highest MCC for subtypes III-B and III-C, respectively. This subtype-dependent variation in model performance motivates the evaluation of combined skew profiles. The performance gain in MCC by the RY-GC-CNN model can be assessed by comparing Fig. 7d with Fig. 6b. While the model-specific MCC values for the single-feature-input models remain below 0.8, the RY–GC CNN model achieves a mean MCC of 0.85. Similarly, the single-feature-input models achieve an average macro F1 score of 0.75, whereas the combined two-channel input model achieves a macro F1 score of 0.80. However, the AUC shows only a marginal increase, from an average of 0.978 for the single-feature models to 0.982 for the RY-GC model. This indicates that the additional RY-GC feature combination contributes primarily to improving the classification of individual samples and reducing misclassification, rather than substantially altering the overall discriminative capability of the model.

## 4 Discussion

This manuscript provides a novel way of analyzing the evolutionary and functional relationship among the CRISPR-Cas systems, which is based on the strand dynamics of direct repeats, particularly the rate of strand separation and hybridization. As the direct repeat is important for all events of the CRISPR-Cas defense mechanism, its strand dynamics should possess the characteristics of that CRISPR-Cas system. However, calculating the MFPTs for a large number of direct repeats, particularly for sequences longer than 25 bp, is computationally expensive. To overcome this limitation, we establish a connection between the spatial arrangement of nucleotides and the strand dynamics of dsDNA segments, as illustrated in Fig. 3 and Fig. 4. To characterize nucleotide arrangement along the 5′ *→* 3′ direction of a sequence, we use cumulative RY, GC, and AT skew profiles (Eqs. 2, 3, and 4). These skew profiles capture different aspects of nucleotide distribution and compositional asymmetry. To investigate the effects of the nucleotide arrangement on strand dynamics, we calculate the mean first-passage times (MFPTs) for strand separation and hybridization using a continuous-time Markov chain (CTMC) incorporating the *sequence-dependent asymmetric cooperativity* model. Our results show that sequences with identical nucleotide composition, i.e., the same GC percentage, can exhibit distinct kinetic behaviors depending on their nucleotide arrangement (Fig. 4). This observation is consistent with the observation in Ref. [27], which indicates that the nucleotide distribution can influence the guide RNA (gRNA) functionality in CRISPR–Cas systems.

Fig. 5 illustrates the overall nucleotide arrangements of direct repeats across different CRISPR-Cas types through cumulative RY and GC skew profiles. We observe a similar RY distribution pattern between Type I and IV, Type III and VI, and Type II and V from the analysis of cumulative RY skew profiles. Interestingly, previous studies have reported evolutionary and functional relationships among these pairs of CRISPR–Cas types. This raises the possibility that the observed similarities in RY-skew profiles capture shared features of nucleotide arrangement that may be associated with the evolutionary or functional relationships among these CRISPR–Cas systems. These observations indicate that comparative analysis of the spatial nucleotide arrangement in direct repeats across CRISPR–Cas subtypes may provide insights into their evolutionary relationships and functional similarities.

Therefore, we used skew profiles to develop a simple CNN-based model for CRISPR–Cas subtype classification. Specifically, we implemented the cumulative RY and GC skew profiles of direct repeats as two input channels in the 1D-CNN architecture (Fig. 2). The performance metrics of this classification are summarized in Fig. 6. We observe similarity in the nucleotide-arrangement pattern among different subtypes, light blue patches in the confusion matrix (Fig. 6a). The subtypes exhibiting similar skew patterns have also been reported in previous studies to share evolutionary and functional relationships. The RY-GC-CNN CRISPR-Cas classification model achieved an overall classification accuracy of 87.15%, an MCC of 0.85, and an AUC of 0.98, indicating the cumulative RY- and GC-skew profiles provide substantial discriminatory information for CRISPR-Cas subtype classification.

To further examine the contribution of individual skew profiles (RY, GC, and AT) to CRISPR–Cas subtype classification and assess the performance gain associated with combining skew profiles, we evaluated three single-channel CNN models. Keeping the model architecture identical to that of the RY-GC-CNN model, we change the input from two channels to a single channel. The results of the single-feature CNN models of subtype classification are illustrated in Fig. 7. We observe that these models performed effectively using only a single feature, as illustrated in Fig. 7d. However, a single skew profile can’t capture all the necessary nucleotide-arrangement patterns, which leads to partial overlap and misclassifications of some subtypes, illustrated via blue patches in Figs. 7a-c. Therefore, combining any two skew profiles provides a more comprehensive representation of nucleotide arrangement and thereby improves the discrimination of individual CRISPR-Cas subtypes.

Our results demonstrate that cumulative RY and GC skew profiles of direct repeats capture informative sequence patterns that enable effective CRISPR–Cas subtype classification using only two sequence-derived features. To evaluate the performance of our RY–GC-CNN model relative to existing repeat-based CRISPR–Cas classification approaches, we compared it with CRISPRClassify CNN-Att, CRISPRClassify, and CRISPRCasTyper (Fig. 8) [19, 18, 17]. The comparison was performed across CRISPR-Cas subtypes using three performance metrics: F1 score, area under the receiver operating characteristic curve (AUC), and Matthews correlation coefficient (MCC). Fig. 8a compares the subtype-specific MCC values across the four models. The RY-GC-CNN model exhibits MCC values broadly comparable to those of the existing models, with differences for subtypes I-A, III-C, and V-F. A similar pattern of comparable performance is observed for the F1 scores (Fig. 8c). Likewise, the AUC values remain similar across the four models for all subtypes (Fig. 8b).

**Figure 8:**
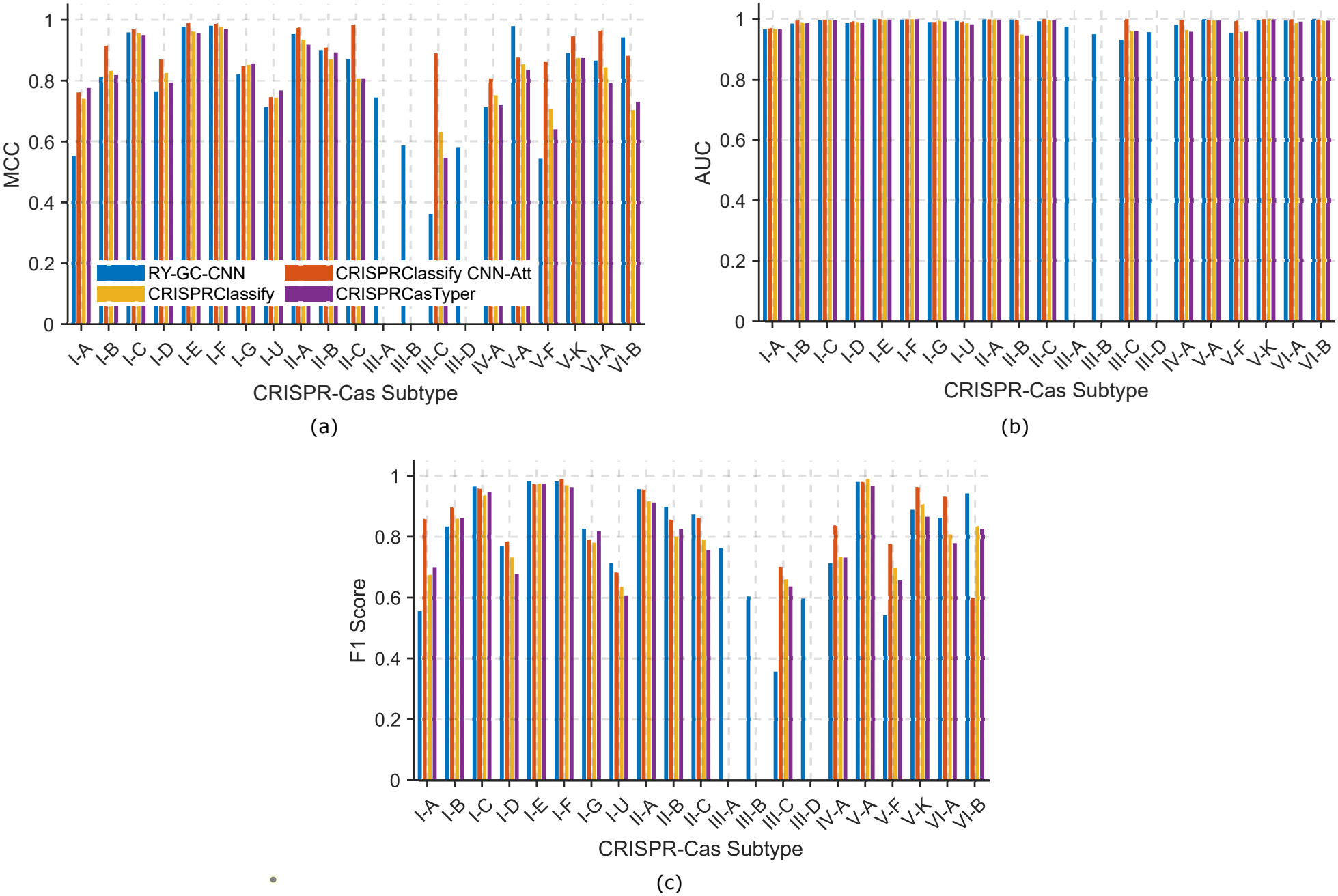
Comparison of the classification performance of our RY–GC-CNN model (blue) with three existing repeat-based CRISPR–Cas classification methods: CRISPRClassify CNN-Att (orange), CRISPRClassify (yellow), and CRISPRCasTyper (purple). **(a)** Subtype-specific Matthews correlation coefficient (MCC). **(b)** Subtype-specific area under the receiver operating characteristic curve (AUC). **(c)** Subtype-specific F1 score.

Interestingly, the RY-GC-CNN achieves comparable classification performance using only two biologically derived sequence features from the direct repeats. This feature economy highlights the potential of nucleotide-arrangement information encoded by skew profiles for CRISPR-Cas subtype classification. Further improvement may be achieved by integrating additional biological/engineered features and by optimizing the CNN architecture shown in Fig. 2.

## Declaration of Interests

The authors declare no competing interests.

## Funding

Support for this work was provided by the Science & Engineering Research Board (SERB), Department of Science and Technology (DST), India, through a Core Research Grant with file no. CRG/2020/003555 and a MATRICS grant with file no. MTR/2022/000086.

## Data Availability

The data, sequences, and algorithms used in the manuscript are available at: https://github.com/Sashik05/Nucleotide-Arrangement-Encodes-Biophysical-Signatures-for-CRISPR-Cas-Classification.git.

## Supplementary Information

### 1 Algorithm for overall skew profile

**Supplementary Figure S1:**
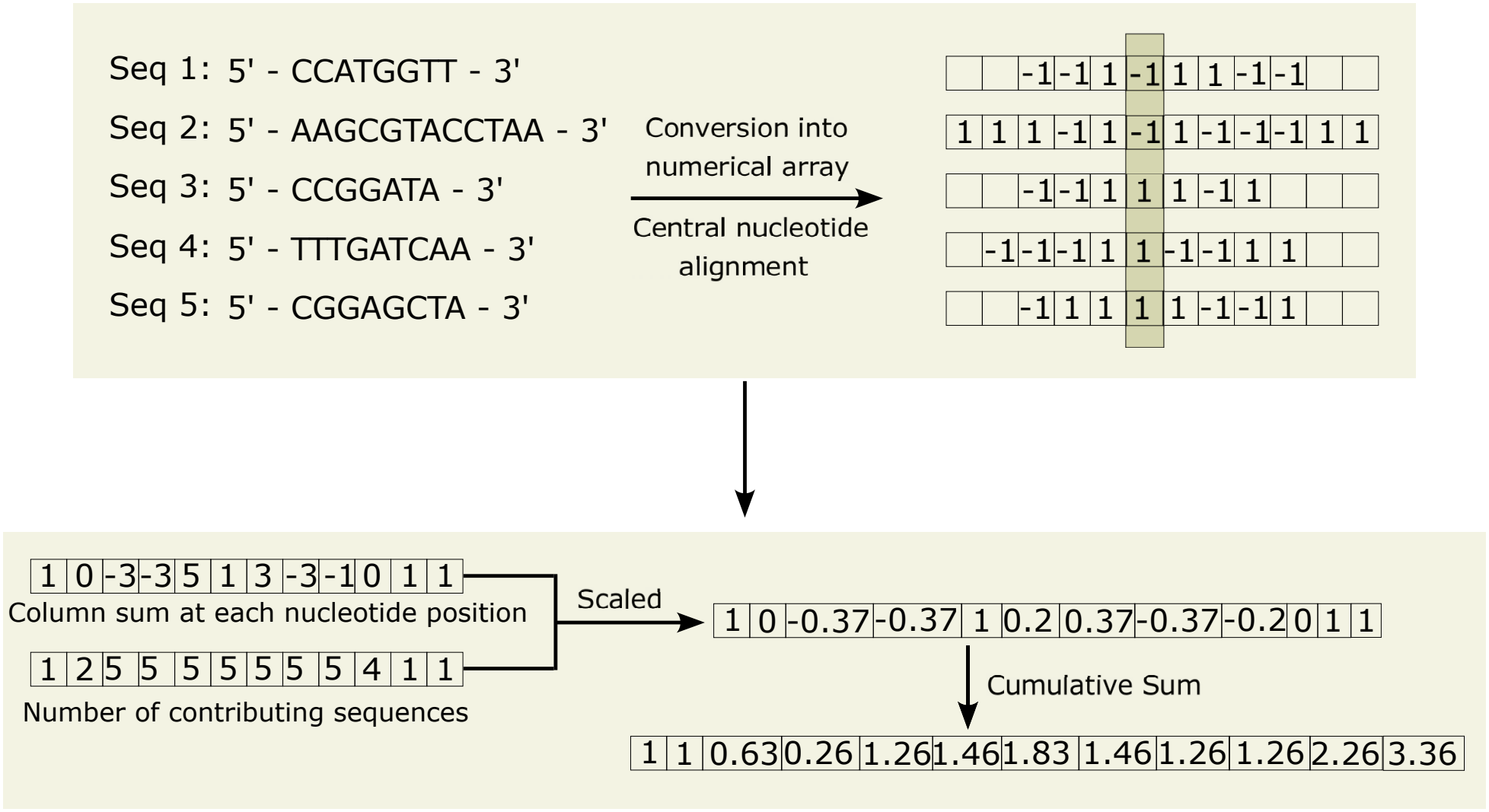
Algorithm for calculating the overall cumulative RY skew profile of a group of sequences. First, the sequences are aligned at their central base positions. Each sequence is converted into a numerical array by assigning +1 to purines (R: A or G) and −1 to pyrimidines (Y: C or T). Missing positions are assigned a value of zero. At each nucleotide position across the aligned sequences, the numerical values are summed and normalized by the number of sequences contributing a nucleotide at that position, excluding missing positions from the normalization count. The resulting position-wise mean RY values are then cumulatively summed to obtain the overall cumulative RY skew profile. Similar algorithms can be applied for the calculation of the cumulative GC and AT skew profiles of a group of sequences.

### 2 Distribution of direct repeats across CRISPR-Cas subtypes in the dataset

**Supplementary Figure S2:**
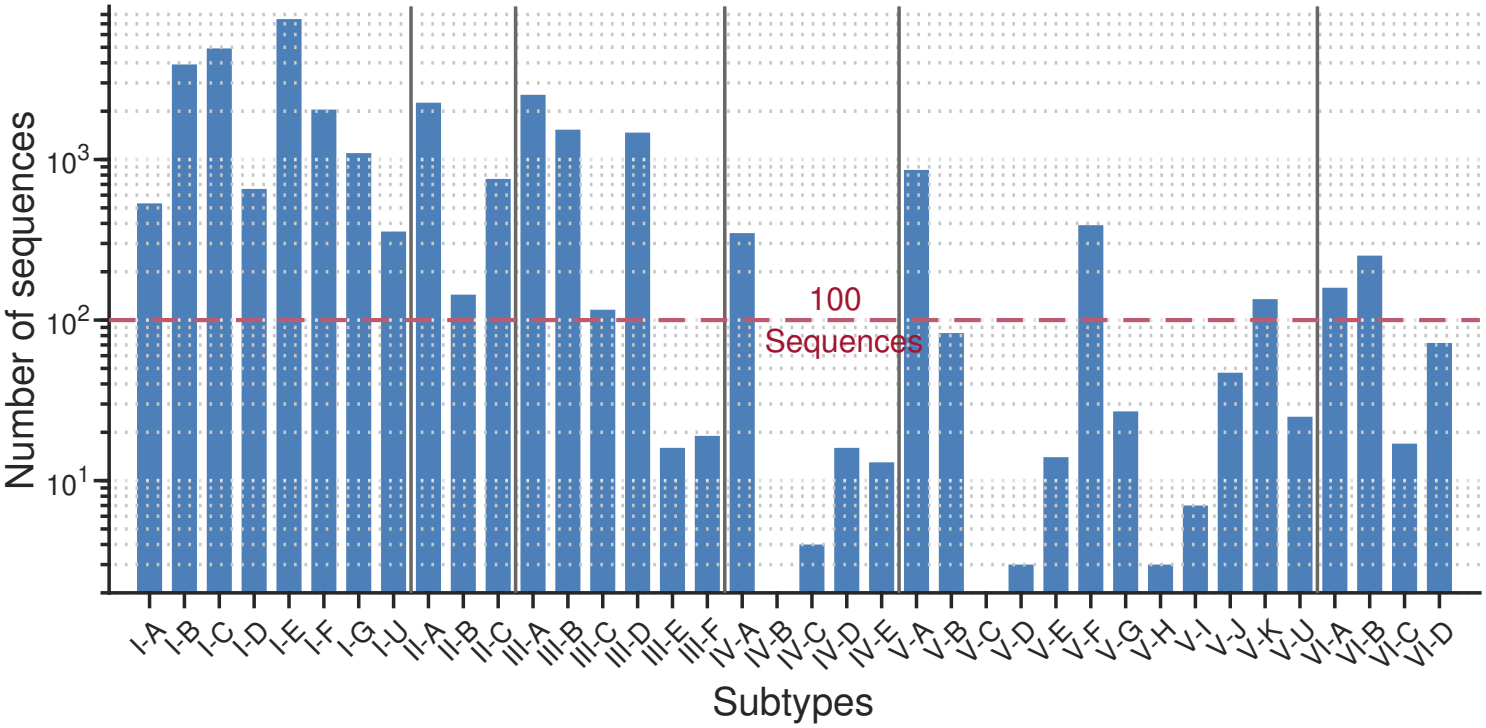
The figure illustrates the distribution of direct repeats across CRISPR-Cas subtypes. The x-axis represents the subtypes, and the y-axis shows the number of direct repeats on a logarithmic scale.

### 3 Cumulative RY- and GC-skew profiles of CRISPR-Cas subtypes

**Supplementary Figure S3:**
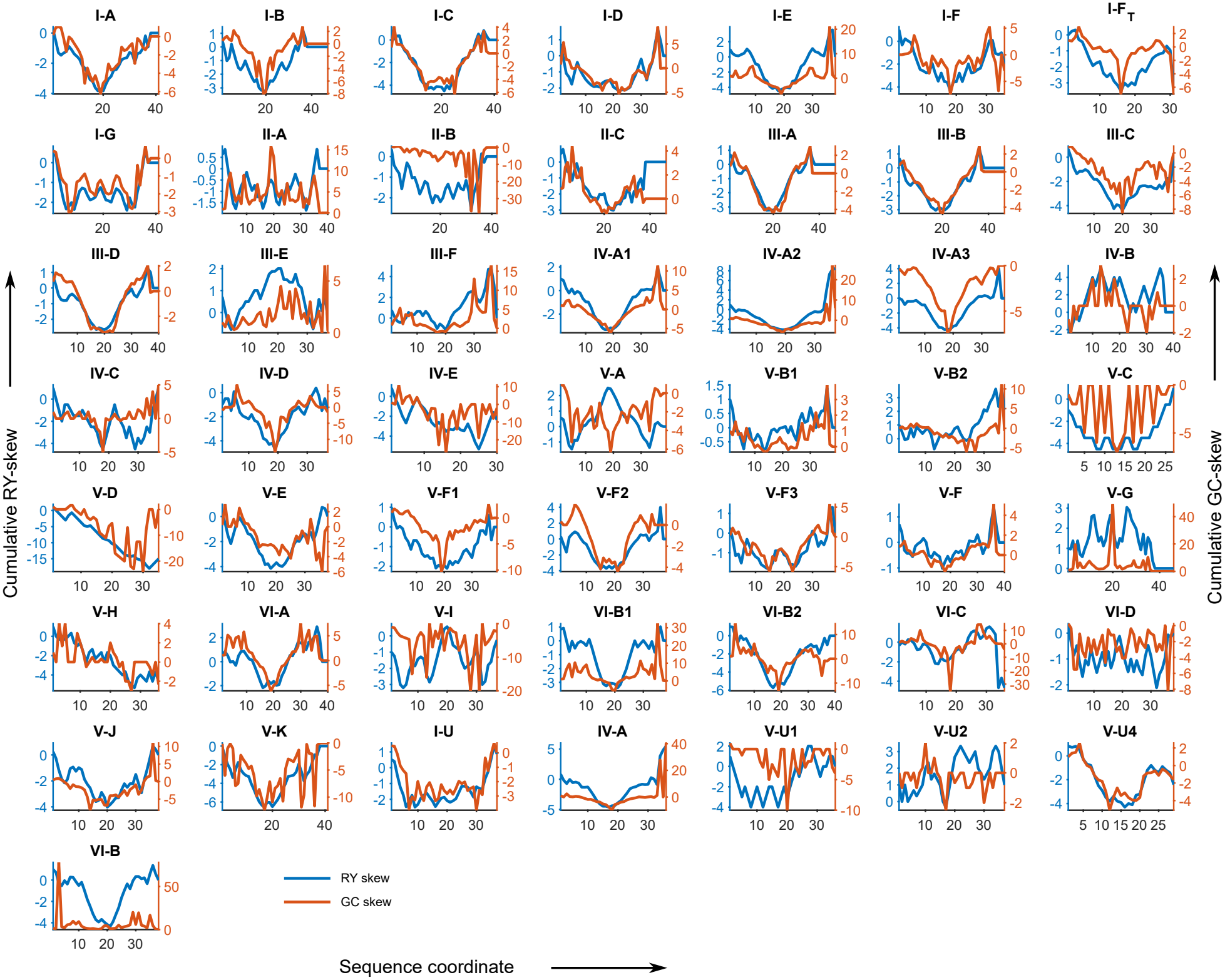
The figure demonstrates the cumulative RY- and GC-skew profiles of CRISPR-Cas subtypes in blue and orange curves, respectively. In each panel, the x-axis represents the base pair position along 5^′^ → 3^′^ of a sequence (sequence coordinate). The left and right y-axes represent the overall cumulative RY and GC skew profiles of a subtype, respectively.

### 4 Parameter section

#### 4.1 Parameters for MFPT calculation

In this manuscript, we have calculated the mean first passage times (MFPTs) for strand separation (unzipping) and hybridization (zipping) using a continuous-time Markov chain (CTMC). The transition rates of the CTMC are characterized using thermodynamic (*p* and *r*) and kinetic parameters (*α* and *β*). *p* and *r* represent the intrinsic rates of formation and dissociation of a single base pair, in the absence of neighboring base pairs, respectively. We consider *r, r*_*AT*_ and *r*_*GC*_ to represent the intrinsic dissociation rates of RY, AT and GC base pairs, respectively. The kinetic parameters, *α* and *β*, represent the catalytic and inhibitory effects of an already formed base pair on its nearest neighbor base pair, respectively.

The zipping and unzipping processes are between two single strands of a dsDNA, indicating that formation and dissociation of a base pair are intramolecular. Therefore, we have assumed the rates for the formation and dissociation of a base pair are independent of the strand concentration. The thermodynamic equilibrium constant of base pairing is expressed as

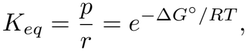

where Δ*G*^*°*^ represents the difference in free energy between the bonded and unbonded states, *R* = 1.9872 cal mol^*−*1^ K^*−*1^ and *T* represent the universal gas constant and the absolute temperature, respectively. The thermodynamic parameters used in this study are based on the experimentally determined nearest-neighbor (NN) parameters reported by SantaLucia and Hicks [56]. We consider separate equilibrium constants for the purine–pyrimidine (RY) class and the AT- and GC-containing classes, denoted by 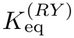, 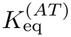, and 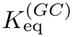, respectively. 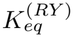 is calculated at *T* = 374 K, which is close to the mean melting temperature calculated across all possible nearest-neighbor (NN) base-pair configurations, *T*_*m*_ = 374.75 K. For this, the free energy difference is 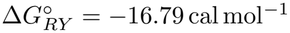. Similarly, 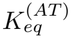 and 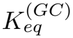 are calculated at *T* = 348 K, close to the mean melting temperature across all possible AT-containing nearest-neighbor (NN) configurations, *T*_*m*_ = 349.05 K. For this, 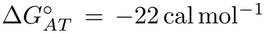 and 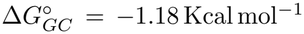, respectively.

For the mean first-passage time (MFPT) calculations, the intrinsic transition rates for hypothetical sequences composed of purines (R) and pyrimidines (Y) were set to *p* = 1.67*k*_*o*_ and *r* = 1.6327*k*_*o*_. For hypothetical sequences composed of A, T, G, and C, the rates were set to *p* = 1.67*k*_*o*_, *r*_*GC*_ = 0.3044*k*_*o*_, and *r*_*AT*_ = 1.611*k*_*o*_. Here, *k*_*o*_ is the characteristic rate scale, taken to be of the order of 10^6^ s^*−*1^, from previous studies of DNA-bubble dynamics [57, 58]. The sequence-dependent cooperativity parameters, *α* for the catalytic effect and *β* for the inhibitory effect, are considered to be 2 and 0.5, respectively. The results presented in this manuscript remain valid under changes in absolute temperature (*T*) and the corresponding thermodynamic equilibrium constant (*K*_*eq*_). At a particular temperature, different values of intrinsic parameters can be considered, provided that *K*_*eq*_ (ratio of *p* and *r*) remains constant. Similarly, any values for *α* and *β* can be considered, provided that *α ≥* 1 and *β ≤* 1 represent the catalytic effect and inhibitory effect, respectively.

#### 4.2 Parameters for repeat-based CNN models

Here, we have used 4 different models depending on the input feature: RY-GC-CNN, RY-CNN, GC-CNN, and AT-CNN, while keeping the CNN architecture the same. We have used *Bayesian optimization* for hyperparameter optimization. For this optimization, we have considered the number of convolutional filters (F), kernel sizes (K), dropout rate (DR), learning rate (LR), L2 regularization coefficient (L2), and scaling parameter of subtype-specific weights (*γ*). The optimized hyperparameters and other parameters used in different models are given in Tab. S1.

**Supplementary Table S1:** Parameters used in the RY-GC-CNN, RY-CNN, GC-CNN, and AT-CNN models.

| Hyperparameter | RY-GC-CNN | RY-CNN | GC-CNN | AT-CNN |
|---|---|---|---|---|
| [*K*<sub>1</sub>, *F*<sub>1</sub>] | [5, 35] | [7, 61] | [3, 59] | [4, 63] |
| [*K*<sub>2</sub>, *F*<sub>2</sub>] | [15, 122] | [12, 86] | [13, 123] | [12, 124] |
| [*K*<sub>3</sub>, *F*<sub>3</sub>] | [15, 214] | [14, 207] | [10, 231] | [14, 253] |
| Dropout rate | 0.22267 | 0.28947 | 0.41929 | 0.39372 |
| Learning rate | 3.57 × 10<sup>−4</sup> | 7.6815 × 10<sup>−4</sup> | 7.94 × 10<sup>−4</sup> | 7.2225 × 10<sup>−4</sup> |
| L2 coefficient | 3.7944 × 10<sup>−7</sup> | 2.4517 × 10<sup>−7</sup> | 8.7985 × 10<sup>−6</sup> | 1.411 × 10<sup>−7</sup> |
| *γ* | 0.80224 | 0.80349 | 0.82648 | 0.83117 |
| Validation frequency | 50 | 50 | 50 | 50 |
| Validation patience | 30 | 30 | 30 | 30 |

### 5 MFPT analysis at 300 K

**Supplementary Figure S4:**
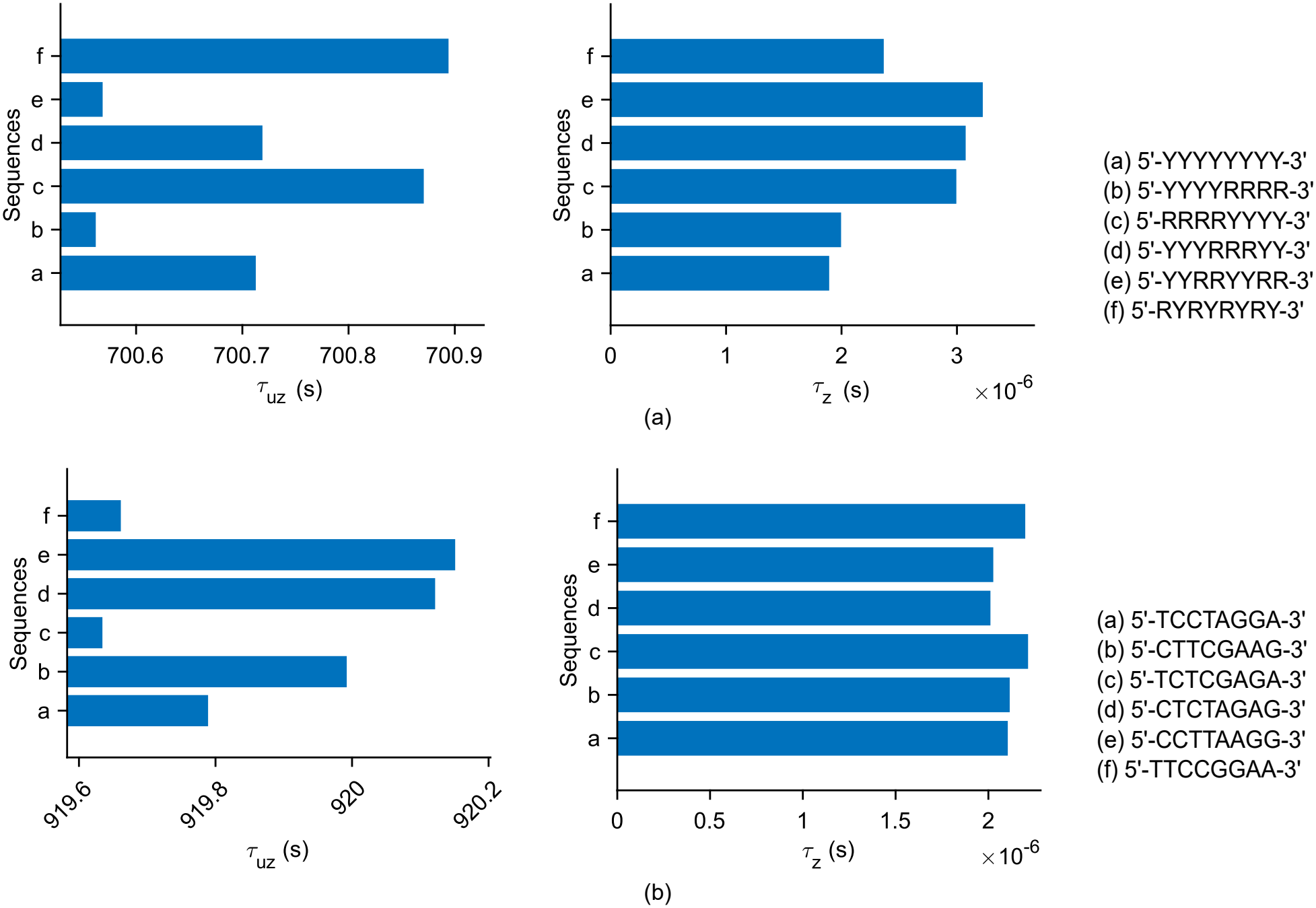
The figure illustrates the MFPT analysis of strand separation and hybridization of 8-bp long sequences at 300 K, well below the base-pair melting temperature. **(a)** Shows the MFPTs of the sequences composed of R-Y base pairs. **(b)** Shows the MFPTs of the sequences with A-T and G-C base pairs. The strand separation MFPT, τ_uz_, varies on the order of seconds to sub-seconds across the sequences in both cases. On the other hand, the hybridization MFPT, τ_z_, does not vary much among the sequences. This behavior can be attributed to the increasing preference for base-pair formation over dissociation at temperatures below the respective melting temperatures of R-Y (374.75 K), G-C (397.4 K), and A-T (349.05 K) base pairs. For this MFPT analysis, we kept α, and β as 2 and 0.5. The intrinsic formation and dissociation rates for R-Y, A-T and G-C base-pairs are p = 1.67k_o_, r = 0.1k_o_, r_GC_ = 0.034k_o_, and r_AT_ = 0.297k_o_ at 300 K.

## Notes

https://github.com/Sashik05/Nucleotide-Arrangement-Encodes-Biophysical-Signatures-for-CRISPR-Cas-Classification.git

### Competing Interest Statement

The authors have declared no competing interest.

